# Duodenal α-synuclein fibrils induce brainstem pathology in parkin-null and wildtype mice

**DOI:** 10.64898/2026.12.17.774976

**Authors:** Ashwaq HS Yehya, Hoa Lam, Mark Mouchamel, Ashwin Katta, Reece Fong, Ninglong Zhang, Hon Wai Koon, Chao Peng, Nigel T Maidment, Elizabeth J Videlock

**Author notes:** Corresponding author: Elizabeth J Videlock, Vatche and Tamar Manoukian Division of Digestive Diseases, 675 Charles E. Young Dr South, MacDonald Medical Research Laboratories, Rm 2736, Los Angeles CA 90095, United States.

## Abstract

Intestinal α-synuclein (α-Syn) seeding produces brainstem pathology in rodent models of Parkinson’s disease (PD). This response has not been evaluated in the context of parkin deficiency, a PD-relevant genetic background. We injected α-Syn preformed fibrils (PFFs) or PBS into the proximal duodenal wall of 12-month-old parkin knockout (PKO) and wildtype mice (n=37) and assessed dorsal vagal α-Syn pathology, duodenal aggregated α-Syn, duodenal IL-1β, and motor function (beam traversal) at 30 days. PKO mice showed a 9.9-fold higher dorsal vagal pSer129-α-Syn inclusion rate after PFF exposure versus PBS (95% CI 2.4-41.9), with inclusions in 11/13 PFF-treated versus 3/9 PBS-treated animals. PFF exposure also increased beam traversal errors across the full cohort of mice. The duodenal α-Syn aggregate response differed by genotype (interaction p=0.019), partly reflecting lower aggregate signal in PBS-injected PKO versus WT mice; neither within-genotype treatment comparison was conclusive. Duodenal IL-1β did not differ by group but correlated with local aggregated α-Syn and, among PFF-treated mice, dorsal motor nucleus α-Syn optical density. Although enhanced susceptibility attributable to parkin loss was not established, intestinal seeding elicited a clear early brainstem pathological response in PKO mice.

## 1. Introduction

Clinical, pathological and experimental evidence supports a “gut-first” subtype of Parkinson’s disease (PD), in which misfolded α-synuclein (α-Syn) originates in the intestine and propagates to the brain via the vagus nerve [1]. Intestinal α-Syn preformed fibril (PFF) administration provides an experimental approach to studying early central responses. In rodent models, serine-129-phosphorylated α-Syn (pSer129-α-Syn) is detectable in the brainstem 30 days after duodenal injection of α-Syn PFFs. Subsequent spread and persistence of pathology vary with factors including age and α-Syn overexpression [2].

We previously found evidence of intestinal mitochondrial stress in an α-Syn overexpression rodent model of PD [3], consistent with other work implicating intestinal mitochondria and mitochondrial damage-related inflammatory signaling in PD [4,5]. α-Syn aggregates can damage mitochondria and activate innate immune signaling [6], while mitophagy, which parkin helps mediate, suppresses mitochondrial damage-induced inflammation [7,8].

Parkin mutations cause early-onset PD, yet parkin knockout (PKO) mice lack spontaneous nigral dopaminergic cell loss [9] and are no more vulnerable to nigral toxins than wildtype (WT) [10,11]. However, their vulnerability under chronic inflammation [12] suggests that the consequences of parkin loss depend on the biological context. Enhanced pathology after intracerebral α-Syn seeding in PINK1-deficient rats [13] further motivates examining α-Syn–associated pathology in models of impaired mitochondrial quality control. We hypothesized that parkin deficiency would exacerbate pathological and functional responses to intestinal α-Syn seeding. Here, we investigated early brainstem α-Syn pathology, motor performance, and intestinal α-Syn aggregation and inflammatory responses following duodenal PFF administration in PKO and wildtype mice.

## 2. Methods

### 2.1 Animals

Parkin knockout (PKO; B6.129S4-*Prkn^tm1Shn^*/J; IMSR_JAX:006582) and wildtype C57BL/6J mice were bred in separate colonies under identical husbandry conditions. The PKO strain was backcrossed to C57BL/6 for more than 20 generations before acquisition by The Jackson Laboratory, as reported by the donating investigator. Mice were maintained on a 12:12 h light-dark cycle with food and water available ad libitum. At 12 months, male and female mice received PBS or PFFs: wildtype PBS, 4F/4M; wildtype PFF, 4F/2M; PKO PBS, 5F/4M; PKO PFF, 9F/5M. Treatment was generally allocated by cage; when mice within the same cage received different treatments, individual mice were randomly assigned. UCLA’s Institutional Animal Care and Use Committee approved all procedures.

### 2.2 PFF generation and duodenal injection

Fibrils were generated from full-length mouse α-Syn (1-140) expressed in BL21 (DE3) RIL cells as previously described [14,15]. Purified monomer (5 mg/mL in Dulbecco’s PBS) was fibrillized by continuous shaking at 37°C. Fibrils were sonicated (QSonica Microson XL-2000; 20 x 0.5-s pulses at setting 2) at 2.5 mg/mL and diluted to 1 mg/mL before use. Both injectates contained 0.2% Fast Green FCF (Sigma-Aldrich, F7252) to confirm intramural delivery. PBS served as the control because monomeric α-Syn can spontaneously fibrillize [16]. For perioperative analgesia, mice were provided with oral carprofen 24 h before surgery and received extended-release buprenorphine (Ethiqa XR, 3.25 mg/kg, subcutaneously) 30 min before surgery. Under isoflurane anesthesia, two 3-µL injections of PFFs (6 µg total) or PBS were made into the proximal duodenal wall 2 and 3 cm distal to the pylorus through a midline laparotomy using a 35-gauge beveled needle (World Precision Instruments) [17]. Mice were euthanized 30 days post injection (dpi).

### 2.3 Behavioral and gastrointestinal testing

Body weight was recorded every four days. Challenging beam traversal [18] was performed at 0 and 30 dpi. Errors per step averaged over five trials constituted the primary beam outcome. One trial was excluded because of incomplete video capture. Fecal pellet output [19] over 60 min in a novel cage and water content were measured at 0, 14 and 30 dpi. Testing and scoring were blinded to genotype and treatment.

### 2.4 Tissue processing

Mice were perfused with ice-cold PBS. A 2-cm segment of proximal duodenum was bisected longitudinally, and one half was frozen for biochemical analyses. Following removal of the intestines, mice were perfused with 4% paraformaldehyde in PBS. Brains were post-fixed overnight in 4% paraformaldehyde, cryoprotected in 30% sucrose, and stored at −80°C. Sections were cut at 40 µm on a cryostat.

### 2.5 Brainstem pSer129-α-Syn immunohistochemistry

Brain sections were pretreated with calf intestinal alkaline phosphatase (Promega, M183A; 1:333) in buffer containing 100 mM NaCl, 50 mM Tris-HCl and 10 mM MgCl₂ overnight at 37°C with agitation [20]. Sections were washed in PBS and incubated in 3% hydrogen peroxide in methanol for 15 min at room temperature. Sections were rinsed in PBS and blocked for 2 h at room temperature in PBS containing 5% normal goat serum, 1% bovine serum albumin and 0.3% Triton X-100. Sections were incubated overnight at 4°C with agitation with anti-pSer129-α-Syn antibody (EP1536Y; Abcam, ab51253; 1:1,000) diluted in blocking buffer. Following three 10-min washes in 3×-concentrated PBS and one 10-min wash in 1× PBS, sections were incubated for 2 h at room temperature with biotinylated goat anti-rabbit secondary antibody (Vector Laboratories, BA-1000; 1:300) in PBS containing 2% normal goat serum and 0.1% Tween 20. Sections were washed in PBS containing 0.1% Tween 20 and incubated with Elite avidin-biotin complex reagent (Vector Laboratories) for 1 h at room temperature. Immunoreactivity was visualized using nickel-enhanced diaminobenzidine (Sigma-Aldrich, D5905) in the presence of hydrogen peroxide. Color development proceeded for 3-5 min, guided by positive control sections, and was terminated by washing in water. Sections were mounted on glass slides, dried, cleared in xylene and coverslipped with Eukitt mounting medium.

### 2.6 Quantification of brainstem α-Syn pathology

Lewy body-like and compact somatic pSer129-α-Syn inclusions were counted in the dorsal motor nucleus of the vagus (DMV) and nucleus of the solitary tract (NTS) in coronal medullary sections (−7.07 to −7.67 mm from bregma [21]). Counts were performed by a single investigator blinded to genotype and treatment, with blinding maintained during re-review. Inclusions classified as low confidence were excluded. Although analysis of intact sections was initially planned, tissue damage necessitated inclusion of partially assessable sections. Coverage of each nucleus was prorated according to the proportion of tissue available for evaluation, estimated in 25% increments on each side and averaged across sides. Section equivalents were calculated by averaging coverage across the DMV and NTS and summing across sections for each mouse. Sections without assessable coverage were excluded. Overall tissue availability ranged from 0.75 to 6.9 section equivalents per mouse. The area postrema was excluded because it was frequently damaged. As a complementary measure of pSer129-α-Syn pathology, optical density (OD) was quantified within manually outlined DMV regions using custom Python code. Pixel-level OD was calculated relative to a section-specific white reference and averaged across RGB channels. Background was defined as the median OD of tissue pixels within a 100-µm band surrounding each outline and subtracted from the mean OD within the outline. Pixels within a 30-µm radius of manually identified artifacts were excluded from both the DMV and background measurements. For each mouse, we calculated the area-weighted mean of background-corrected OD across all assessable DMV outlines (n=35 mice).

### 2.7 Duodenal aggregated α-Syn dot blot

Aggregated α-Syn was quantified by dot blot as previously described [22], with modifications. Total protein was extracted from duodenal tissue using RIPA lysis buffer and quantified by BCA assay. Lysates were initially adjusted to a common protein concentration and spotted onto nitrocellulose membranes (1.5 µg protein per spot). Membranes were air-dried for 30-60 min at room temperature and blocked for 30 min in Tris-buffered saline containing 5% skim milk and 0.1% Tween 20. Membranes were incubated with an antibody against aggregated α-Syn (MJFR-14-6-4-2; Abcam, ab209538) at 1:2,000 in blocking buffer for 2 h. Following washing, membranes were incubated with an HRP-conjugated secondary antibody (Jackson ImmunoResearch, 711-035-152, 1:10,000) for 2 h at room temperature. Immunoreactivity was detected by enhanced chemiluminescence using a ChemiDoc imaging system (Bio-Rad). Images were analyzed in Fiji (ImageJ). Membrane background was corrected using a rolling-ball algorithm (50-pixel radius), and spots were quantified using fixed-diameter circular regions of interest with the MicroArray Profile plugin. Residual background was corrected by subtracting the median signal from three unspotted regions. Repeat BCA measurements identified residual differences in protein concentration; dot blot signals were therefore divided by the remeasured sample protein concentrations.

### 2.8 Duodenal IL-1β ELISA

IL-1β concentrations in duodenal tissue lysates were measured in duplicate using a mouse IL-1β ELISA kit (Proteintech KE10003) according to the manufacturer’s instructions. Lysates were initially diluted to a nominal common protein concentration. Actual protein concentrations of the diluted lysates were subsequently determined by BCA assay and used to normalize IL-1β measurements.

### 2.9 Statistical analysis

The mouse was the unit of analysis. Models included treatment, genotype, their interaction, and sex as an additive covariate because groups were unbalanced for sex. Continuous outcomes were analyzed using linear regression. Beam errors and fecal pellet output models included the corresponding baseline measurements. Fecal water content was analyzed separately at 14 and 30 dpi without baseline adjustment because baseline measurements were unavailable for all PBS-treated PKO mice. Exploratory analyses examined sex-associated differences and treatment-by-sex interactions across genotypes. Small group sizes limited assessment of sex-specific treatment effects within genotypes. Dot blot signals and IL-1β concentrations were log_10_-transformed. For nine IL-1β measurements below the lowest ELISA standard concentration (7.8 pg/mL), we assigned half that concentration, corrected for the threefold sample dilution, and normalized to protein concentration. Negative binomial inclusion count models used the log of assessable section equivalents as an offset. Within-PKO contrasts came from the full model, with a separate PKO-only sensitivity fit. We tested whether the PFF effect differed between genotypes using a likelihood ratio test and estimated the magnitude of the interaction with a 95% profile likelihood confidence interval. Pooled inclusion, optical density, IL-1β, and beam estimates used additive models. Within-genotype contrasts for biochemical and beam outcomes were Sidak-adjusted. The primary within-PKO brainstem contrast was not multiplicity-adjusted. Correlations used Spearman’s rho. For group-centered analysis, each variable was log_10_-transformed and centered on its genotype-by-treatment cell before ranking. Tests were two-sided (α=0.05), without global adjustment across endpoints. Statistical analyses were performed in R (version 4.6.2).

## 3. Results

### 3.1 Recovery and gastrointestinal function following duodenal injection

All 37 mice survived to 30 dpi. Body weight fell 9-13% after surgery, then increased in every group. At 30 dpi, PFF-injected mice had numerically greater weight loss relative to baseline than PBS-injected mice (difference −2.4 percentage points, 95% CI −4.9 to 0.1; p=0.056), with no treatment-by-genotype interaction (p=0.97). Fecal pellet output and water content showed no detectable treatment, genotype, or treatment-by-genotype effects at 14 or 30 dpi (all p>0.1, Fig. S1). Pellet output showed little within-animal stability between 0 and 30 dpi (ρ=0.10). In exploratory analyses, males had higher fecal water content than females at both 14 dpi (adjusted difference 9.3 percentage points, 95% CI 3.2-15.5) and 30 dpi (10.8 percentage points, 95% CI 5.7-15.9). Table S1 reports sex contrasts and treatment-by-sex tests across outcomes.

### 3.2 Duodenal PFF injection increased dorsal vagal pSer129-α-Syn pathology

A total of 120 inclusions were identified across 35 assessable mice. Inclusions were present in 11/13 PFF-treated versus 3/9 PBS-treated PKO mice. Representative images are shown in Fig. 1A-B. Within PKO mice, PFF injection increased the inclusion rate (inclusions per section-equivalent) 9.9-fold after adjustment for sex (95% CI 2.4-41.9; p=0.002, Fig. 1C). A PKO-only fit gave a similar estimate (9.8, 95% CI 2.7-35.7). Across all 35 assessable mice, PFF exposure increased inclusion rates 7.2-fold compared with PBS (95% CI 2.6-19.4). The increase was 5.0-fold in WT mice (95% CI 1.2-21.2). The ratio of the PFF-associated fold change in PKO to that in WT mice was 2.0 (95% CI 0.27-15.3; interaction p=0.495). Most inclusions were in the DMV (81% overall, 82% in PKO-PFF mice). Pooling both genotypes, the PFF-associated increase in inclusion rate persisted when analysis was restricted to intact tissue (8.8-fold, 95% CI 2.0-39.3) or the more intensely stained of two batches (12.7-fold, 95% CI 3.4-48.0, Table S2). Across genotypes, DMV optical density was significantly higher in PFF versus PBS mice (+5.2 × 10⁻³ OD units above background, 95% CI 0.1-10.3 × 10⁻³, p=0.046, Fig. 1D).

**Figure 1.**
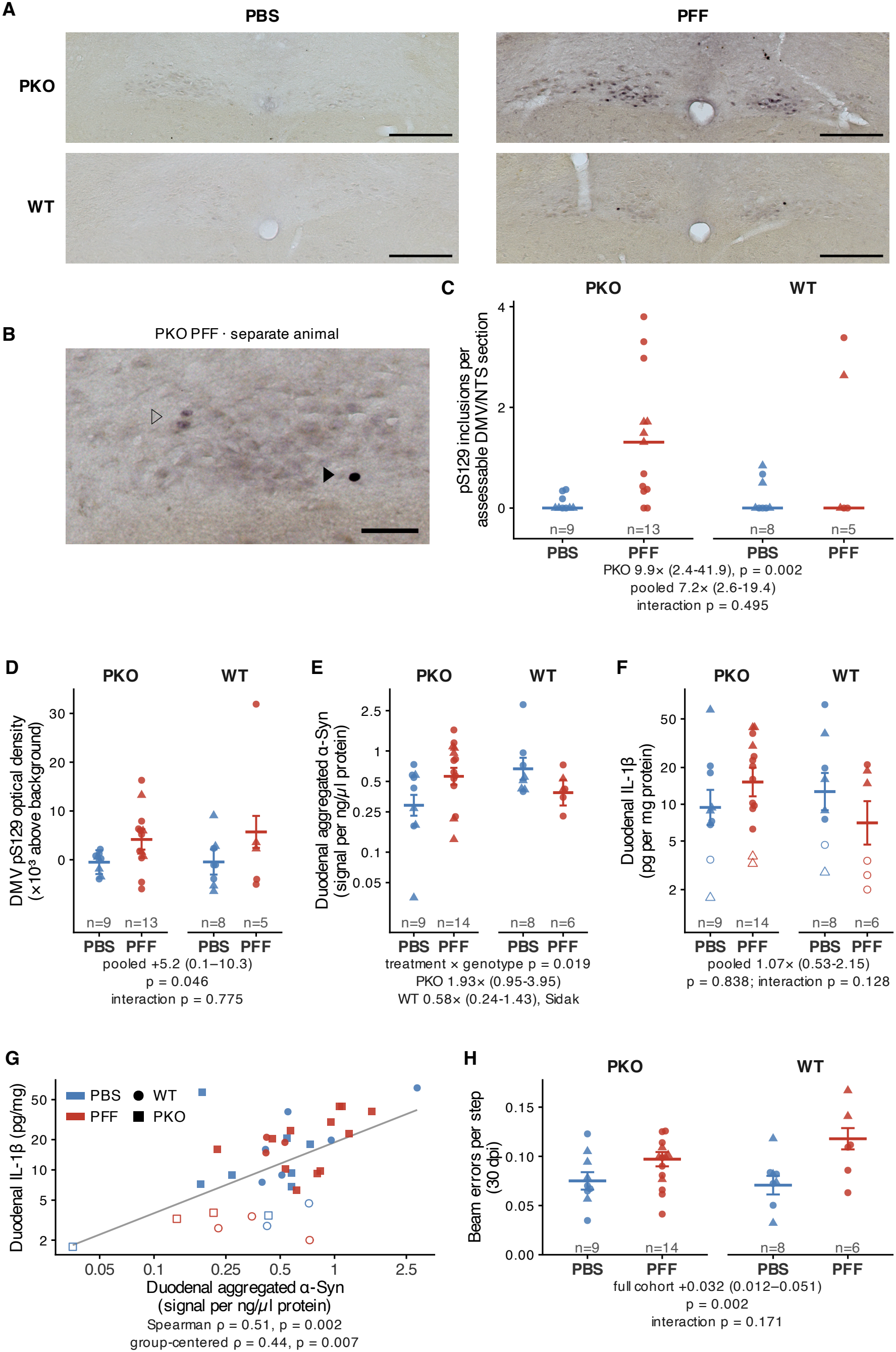
Brainstem pSer129-α-Syn pathology, duodenal α-Syn aggregation and IL-1β, and motor performance in parkin-null and wildtype mice 30 days after duodenal PFF or PBS injection. (A) Representative medullary sections from PKO and wildtype mice 30 days after duodenal PBS or PFF injection. (B) Higher power image from a different PKO PFF mouse: filled arrowhead, Lewy body-like inclusion; open arrowhead, compact inclusions. (C) Inclusions per assessable section equivalent; bars, group medians. (D) Background-corrected DMV pSer129 optical density. (E) Duodenal aggregated α-Syn. (F) Duodenal IL-1β. (G) IL-1β versus aggregated α-Syn on log-log axes; line, descriptive unadjusted least-squares fit of log_10_-transformed values; squares, PKO; circles, wildtype (WT). (H) Beam errors per step at 30 dpi. Points represent mice; C-D include n=35, E-H include n=37. In C-F and H, circles represent females and triangles represent males. Open symbols in F-G indicate IL-1β measurements below the lowest ELISA standard concentration. D-F and H show sex-adjusted model means ±SE, additionally baseline-adjusted in H; E-F are geometric means (back-transformed from log_10_). Annotations show 95% confidence intervals. The PKO contrast in panel C was not adjusted for multiple comparisons; contrasts in panel E used the Sidak adjustment. Pooled estimates use additive models; interactions and group means use full models. Scale bars: A, 200 µm; B, 50 µm.

### 3.3 Duodenal α-Syn aggregate abundance correlated with IL-1β

Duodenal aggregated α-Syn dot-blot signal showed a treatment-by-genotype interaction (F(1,32)=6.06, p=0.019, Fig. 1E) but neither individual genotype PFF/PBS contrast reached statistical significance: PKO 1.93 (95% CI 0.95-3.95, p=0.073), WT 0.58 (95% CI 0.24-1.43, p=0.308). PBS-injected PKO mice had lower signal than PBS-injected WT mice (p=0.022, uncorrected), contributing to the interaction. Excluding one wildtype PBS mouse with reproducibly high signal retained the interaction (p=0.042). Protein-normalized duodenal IL-1β showed no clear group difference (pooled PFF/PBS ratio 1.07, 95% CI 0.53-2.15; interaction p=0.128; Fig. 1F). IL-1β correlated with aggregated α-Syn (ρ=0.51, p=0.002), which persisted after group centering to account for differences in average levels among the four genotype-treatment groups (ρ=0.44, p=0.007) and exclusion of the nine measurements below the lowest standard concentration (ρ=0.41, p=0.032; Fig. 1G).

Among PFF-treated mice (n=18), duodenal IL-1β correlated with DMV optical density (ρ=0.53, p=0.023), including after adjustment for genotype and sex (partial ρ=0.54, p=0.029). Its correlation with brainstem inclusion rate was ρ=0.46 (p=0.052). Duodenal aggregated α-Syn did not significantly correlate with either brainstem inclusion rate (ρ=0.03, p=0.899) or DMV optical density (ρ=0.22, p=0.390). Table S3 summarizes the exploratory correlations.

### 3.4 Duodenal PFF injection increased beam traversal errors

PFF injection increased beam errors across the cohort (difference 0.032 errors/step after adjustment for baseline performance, genotype, and sex, 95% CI 0.012-0.051; p=0.002; Fig. 1H). The treatment effect persisted after additional adjustment for traversal time at 30 dpi (p=0.004). The within-PKO contrast and genotype-by-treatment interactions were not statistically significant (p=0.133 and p=0.171, respectively). Among PFF-injected mice, beam errors were inversely correlated with DMV/NTS inclusion rate (n=18, Spearman’s ρ=−0.48, unadjusted p=0.046).

## 4. Discussion

Duodenal α-Syn fibrils produced early dorsal vagal pSer129-α-Syn pathology in PKO mice, with inclusions in 11 of 13 PFF-treated animals and a nearly tenfold increase in inclusion rate relative to PBS controls. PFF injection also impaired beam traversal across the cohort. The duodenal aggregate response differed by genotype, but the brainstem inclusion estimate was too imprecise to rule a genotype difference in or out. We found no clear genotype differences in DMV optical density, motor impairment, or duodenal IL-1β. These findings extend intestinal seeding to a genetic background relevant to familial PD and separate the local aggregate response from the early central and functional ones.

Although intestinal fibril administration might be expected to increase local aggregate abundance, previous work showed variable duodenal aggregate signals after PFF injection, with smaller numerical elevations at later time points [17]. Thus, a substantial increase at 30 dpi may not be a consistent feature of this model. In our study, aggregate signal was numerically higher after PFF injection in PKO mice and lower in wildtype mice, but the within-genotype estimates were too imprecise to conclude that parkin loss increased aggregation. The lower signal in PBS-treated PKO mice partly explains the interaction. Despite extensive backcrossing and identical husbandry conditions, potential contributions of residual donor-strain genetic variation and cage-associated microbiota differences cannot be excluded. The dot blot measures aggregate immunoreactivity at a single time point and cannot distinguish retained injected fibrils from newly formed endogenous aggregates. Because only one longitudinal half of the injected segment was analyzed, spatial variation may also have affected the measured signal. Sampling the full circumference in future studies could reduce this variability.

Duodenal IL-1β correlated with α-Syn aggregate abundance, including after accounting for differences in average levels among genotype-treatment groups. Among PFF-treated mice, IL-1β also correlated with DMV optical density after adjustment for genotype and sex. These exploratory findings connect an intestinal inflammatory measure with both local aggregation and brainstem pathology, despite the absence of detectable treatment or genotype effects on IL-1β levels. Given evidence that enteric α-Syn activates caspase-1 inflammasome signaling [4] and that neuronal NLRP3 is a substrate of parkin [23], we anticipated a greater inflammatory response to PFFs in PKO mice. However, these measurements cannot establish a causal relationship between aggregation and inflammation or determine whether inflammasome activation contributes to the association.

Notably, duodenal aggregate burden did not track brainstem pathology within animals. The different assays employed in the two tissues limit interpretation of this finding, and aggregate abundance may not reflect seeding activity. Measuring intestinal seeding activity alongside aggregate burden in future studies could help clarify which local changes accompany central pathology. The inverse association between beam errors and brainstem inclusion rate was unexpected. This exploratory association does not establish a protective effect of inclusions, and the pathological basis of the motor impairment remains unresolved. The absence of detectable changes in fecal pellet output does not exclude gastrointestinal dysfunction. Pellet output provides a limited assessment of gastrointestinal transit. Delayed bead expulsion and prolonged whole-gut transit have been observed in this model at 60 dpi [17], but neither measure was assessed here.

Assessment at 30 dpi demonstrated an early brainstem response to duodenal PFFs in PKO mice, while leaving open whether parkin deficiency influences subsequent progression. Enhanced pathology after intracerebral seeding in PINK1-deficient rats [13] provides additional rationale for examining how mitochondrial quality control influences responses to α-Syn seeding, although the affected gene and seeding site differ. Beyond its role in mitophagy, parkin regulates α-Syn expression and chaperone-mediated autophagic degradation [24]. Parkin deficiency has also been associated with increased α-Syn phosphorylation following nigral α-Syn overexpression in mice [25] and the formation of seeding-competent α-Syn aggregates in human iPSC-derived neurons [26]. Larger cohorts, particularly of wildtype PFF-treated mice, would allow a more precise comparison between genotypes. Developmental compensation in germline knockouts [27] and PFF-associated inhibition of parkin in wildtype mice [28] could also contribute to the absence of a clear genotype difference, although neither was tested here.

Although both sexes were represented and analyses accounted for sex, the small and unevenly distributed groups limited our ability to detect sex-dependent treatment responses, particularly within genotypes. Longer-term studies could determine whether the early genotype-dependent intestinal response is accompanied by persistent progression of central pathology.

## 5. Significance statement

Duodenal alpha-synuclein fibrils produce dorsal vagal alpha-synuclein inclusions within 30 days in parkin-deficient mice.

## 6. Authors’ statement

All authors have reviewed the manuscript and have agreed to the manuscript’s contents, the author list, and the author contribution statements. We confirm that this manuscript has not been published elsewhere and is not under consideration by another journal.

## 7. Data and code availability

Source data are publicly available on Figshare (https://doi.org/10.6084/m9.figshare.35309632.v1). Analysis code and rendered Quarto reports are publicly available on GitHub (https://github.com/videlock/parkin-duodenal-pff).

## 9. CRediT authorship contribution statement

Ashwaq HS Yehya: investigation, validation; Hoa Lam: investigation, validation; Mark Mouchamel: investigation; Ashwin Katta: investigation; Reece Fong: investigation; Ninglong Zhang: investigation; Hon Wai Koon: investigation, resources; Chao Peng: methodology, supervision; Nigel T Maidment: methodology, resources, writing - review & editing, supervision; Elizabeth J Videlock: conceptualization, methodology, validation, formal analysis, data curation, writing - original draft, review & editing, supervision, funding acquisition

## 11. Acknowledgements

We thank Collin Challis and Viviana Gradinaru for assistance with the gut injection model, Bishuang Cai for the use of her Keyence digital microscope, Will Zeiger for positive control samples, and Harry V. Vinters for helpful review of pathology.

## 12. Declaration of Generative AI and AI-Assisted Technologies in the Manuscript Preparation Process

During the preparation of this work the authors used Claude (Anthropic) to assist with statistical analysis in R, to verify reported values against the source data, to identify and check references, to write the code that produces the figure panels from the analyzed data, and to draft and edit text. ChatGPT (OpenAI) was also used to assist with manuscript framing and editing, statistical verification and figure preparation. No AI tool was used to score, classify or measure histological material: all pSer129 inclusions were identified, typed and reviewed by a blinded human observer, and the densitometric and immunohistochemical quantification used deterministic image-analysis code without any machine-learning component. After using these tools the authors reviewed and edited the content as needed and take full responsibility for the content of the published article.

